# PlastBurstAlign: Parallel marker extraction and alignment across thousands of plastid genomes

**DOI:** 10.64898/2026.12.07.772078

**Authors:** Thanina Hamitouche, Arron Weber, Michael Gruenstaeudl

**Author notes:** Correspondence: Michael Gruenstaeudl.

## Abstract

**Premise:** Complete plastid genomes remain widely used in plant phylogenomics. However, existing tools for automated plastid marker extraction and alignment lack the parallelization and memory management needed to process thousands of plastomes efficiently.

**Methods:** PlastBurstAlign is an open-source Python command-line tool that extracts, standardizes, and groups markers from complete plastomes for alignment. Its task parallelization strategy schedules concurrent alignments by estimated cost, assigns one or more threads per alignment, and limits memory use through selective disk reads, incremental output, and bounded task submission. We benchmarked its runtime, peak memory use, speedup, and efficiency at multiple thread budgets across five plastome datasets of varying sizes.

**Results:** The parallelization strategy substantially reduced runtime for marker extraction and alignment, with diminishing returns at higher thread budgets. Sixteen threads was the highest tested setting to consistently shorten runs, which took 18.2 s to 20.7 min on a standard multicore workstation. Peak memory use varied by dataset and extraction mode and generally rose with thread count.

**Conclusions:** PlastBurstAlign generates marker alignments for phylogenomic analysis from thousands of plastomes in minutes, enabling researchers to study plant evolution at a scale previously computationally prohibitive. It is freely available at https://github.com/michaelgruenstaeudl/PlastBurstAlign.

## INTRODUCTION

Plastid genomes remain an important resource for phylogenetic and comparative genomic studies of plants. Their relatively conserved architecture, moderate mutation rates, and phylogenetically informative regions facilitate alignment-based evolutionary inferences (Mower and Vickrey, 2018), while variation in mutation rates across their genes, introns, and intergenic spacers provides phylogenetic signal at different taxonomic levels (Escobari et al., 2021; Roestel et al., 2024). Plastid genomes, therefore, remain widely used as phylogenomic markers, sustaining a considerable annual output of newly sequenced genomes and comparative studies (Tonti-Filippini et al., 2017; Dong et al., 2023), despite increasing competition from nuclear genome data for scientific attention (e.g., Zhang and Ma, 2024). From 2016 to 2025, NCBI Nucleotide (Sayers et al., 2025) gained an average of about 3,000 complete, unique angiosperm plastome records annually while PubMed (Lu, 2011) added about 100 plastid phylogenomic publications annually on average (Figure 1). By the end of 2025, the totals reached 30,081 plastid genome records and 1,052 plastid phylogenomic publications, respectively. However, these rates may underestimate the actual growth because some plastome records and publications are not indexed in these databases (Frandsen et al., 2019).

**Figure 1.**
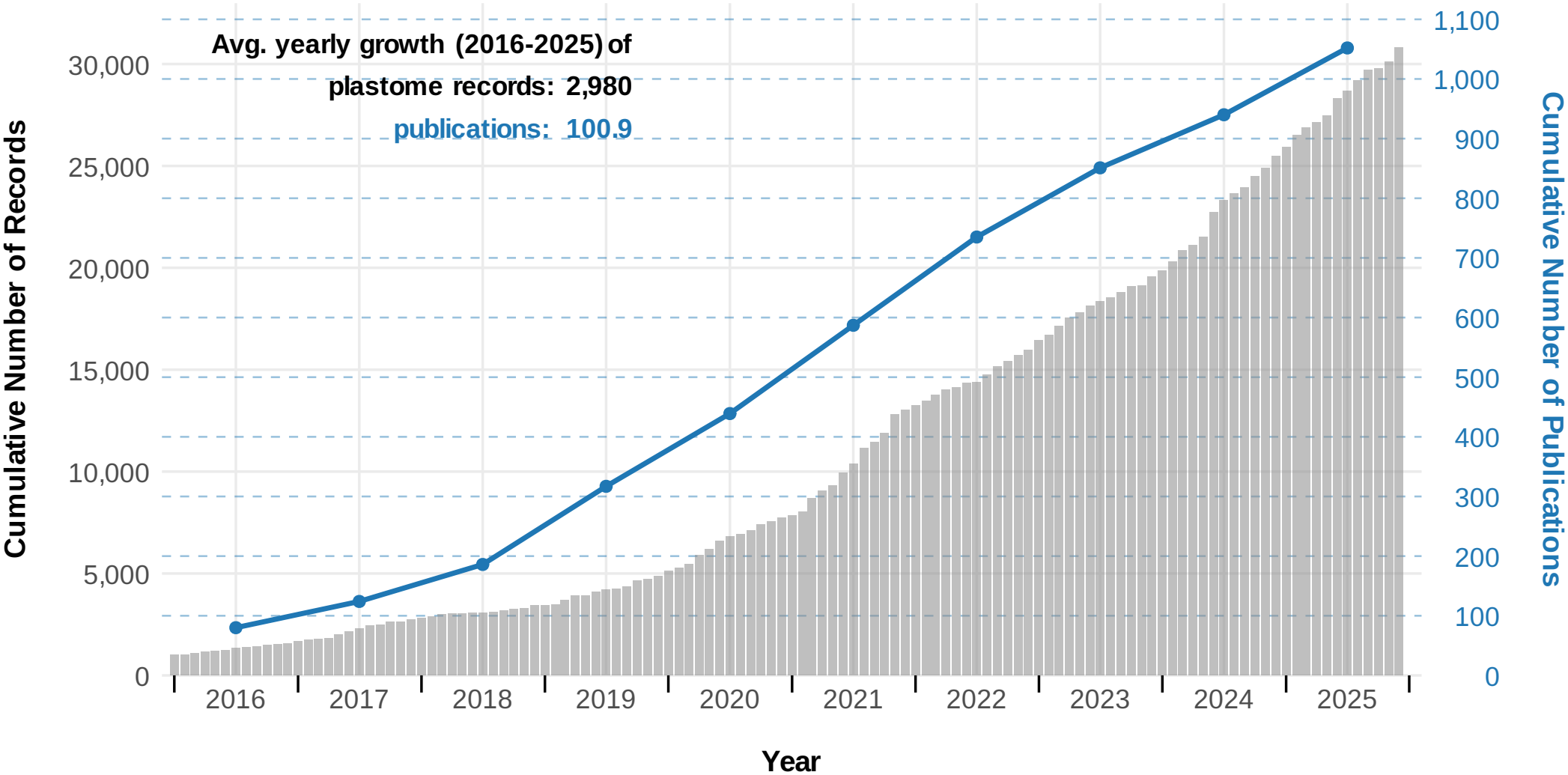
Accumulation of complete, unique plastid genomes of flowering plants on NCBI Nucleotide and of plastid phylogenomic publications in PubMed from 2016 to 2025. Gray bars show monthly cumulative genome counts (left axis), and the blue line shows year-end cumulative publication counts (right axis). We counted publications containing the term “plastid genome”, “chloroplast genome”, or “plastome” together with “phylogenomic*” in either the title, abstract, or keywords.

Individual plastid phylogenomic studies appear to analyze increasingly large datasets, as plastid genome records in sequence databases are increasing proportionally faster than the phylogenomic studies using them (Figure 1). The scale of plastid phylogenomics has expanded from dozens of genomes in early angiosperm-wide analyses (e.g., Jansen et al., 2007; Moore et al., 2007) to hundreds in many contemporary studies, such as the 696 plastomes analyzed by Zhang et al. (2025b) and the 910 analyzed by Grass Phylogeny Working Group III (2025). The largest plastid phylogenomic datasets comprise thousands (e.g., Li et al., 2021; Yang et al., 2022) or even tens of thousands of plastomes (e.g., Gitzendanner et al., 2018; Shrestha et al., 2026). Phylogenomic analysis software must scale with growing datasets (Minh et al., 2020). In plastid phylogenomics, this means extending existing workflow automation approaches (Guo et al., 2022; Zhang et al., 2025a) to scale sequence extraction and alignment to thousands or even tens of thousands of plastomes within practical runtime and memory limits.

Multiple sequence alignment (MSA) is central to sequence-based phylogenomics at any dataset size (Kapli et al., 2020). Extracting homologous genomic regions can be computationally demanding (Cai et al., 2022), and aligning them can become a major bottleneck as datasets grow (Tseng et al., 2025). The distinctive structure of plastid genomes (Jansen and Ruhlman, 2012) and frequent annotation errors (Mehl and Gruenstaeudl, 2021) further complicate both steps. For example, the two inverted repeats (IRs) that separate the single-copy regions of typical quadripartite plastomes (Mower and Vickrey, 2018) should appear only once in alignments to avoid double-counting (Armijos Carrion et al., 2020). The mosaic structure of plastomes (Escobari et al., 2021) also calls for region-specific alignment strategies, such as amino acid-guided nucleotide alignment for protein-coding genes and direct nucleotide alignment for introns and intergenic spacers (Ranwez et al., 2018; Roestel et al., 2024). Moreover, plastid genomes can vary in length and gene order even among closely related taxa (Weng et al., 2013; Charboneau et al., 2021). To generate accurate MSAs, homologous regions must be extracted, grouped, and aligned across all input genomes; otherwise, nonhomologous regions may be unintentionally aligned, compromising downstream phylogenetic analyses (Figure 2). These challenges call for software that automatically handles plastome-specific complexities during preparation and alignment of large phylogenomic datasets.

**Figure 2.**
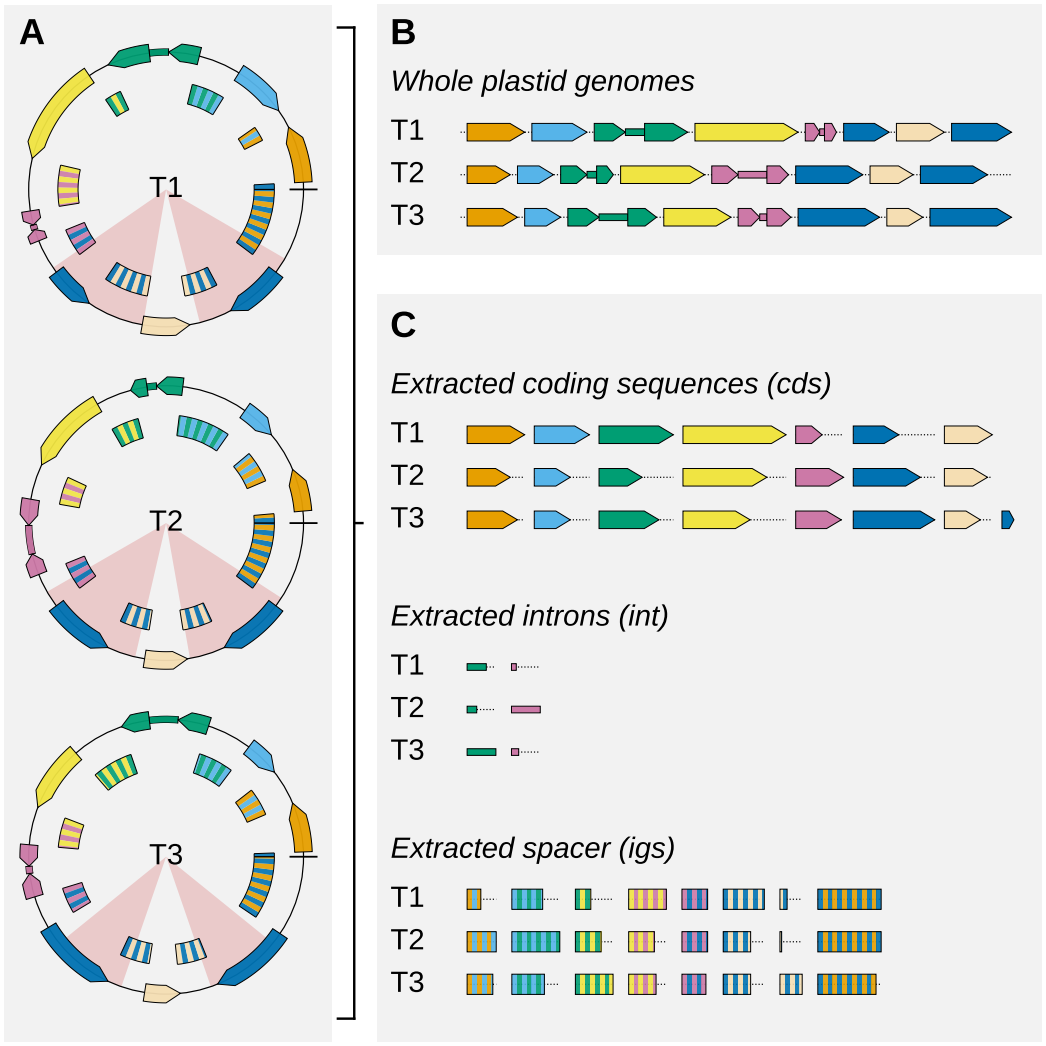
Schematic comparison of whole plastome and marker-wise alignment strategies. (A) Three hypothetical plastid genomes (T1–T3) vary in gene, intron, intergenic spacer, and IR lengths (IRs shown as pink wedges) and in the orientation of several genes. (B) Whole plastome alignment can place structurally or positionally different regions in the same alignment columns when plastome length and IR boundaries vary. (C) By extracting and grouping corresponding coding sequences, introns, and intergenic spacers, the marker-wise strategy aligns each marker class independently, reducing the risk of aligning nonhomologous regions.

Several software tools exist that automate the extraction and alignment of homologous regions from plastid genomes. However, we found that some of their features currently do not work as intended and, more importantly for large datasets, that their designs provide limited support for task parallelization, memory management, or both, creating bottlenecks when processing hundreds or thousands of plastomes. PhyloSuite (Zhang et al., 2020), for example, is a GUI-driven Python tool for plastome marker extraction and alignment with documented support for parallel sequence alignment. However, when employing it, we found that neither duplicate resolution nor gene-name standardization worked as intended and that alignment runtimes did not scale with thread count (Supplemental Table 1). OGU (Wu et al., 2025) is a Python toolkit with similar functionality, including gene-name standardization and duplicate handling. Its authors reported that aligning 2,253 files took about eight hours under default settings (Wu et al., 2025, p. 6). We likewise observed long alignment runtimes when employing OGU and also found that it incorrectly assigned some equivalent annotation variants of the same locus to separate marker groups (Supplemental Table 1). PlastidHub (Zhang et al., 2025a) is a GUI-driven web platform with again similar functionality, including extensive options for marker extraction, name standardization, and IR deduplication. However, when employing it, we found that it caps extraction at 50 genomes per run and alignment at 150 sequences per run and 10 kb length per sequence, reducing its suitability for large-scale plastome analyses (Supplemental Table 1). Other tools offer similar functionality (e.g., Chen et al., 2023) but again some features appear to malfunction or have serious design limitations, especially regarding parallel processing. Therefore, to our knowledge, no current tool combines comprehensive plastome region extraction, marker-specific grouping, feature-name standardization, duplicate annotation handling, and support for user-selected alignment software with effective task parallelization for marker extraction and alignment, multithreading within alignments, and explicit memory management to process thousands to tens of thousands of plastid genomes within practical runtime and memory limits.

The existing tools for plastid marker extraction and alignment are inadequate for many contemporary phylogenomic datasets, and their limitations will likely worsen as datasets expand. Researchers therefore need a modular, highly configurable command-line tool that accommodates the distinctive organization of plastid genomes and scales both marker extraction and alignment. The tool should extract protein-coding sequences, tRNAs, rRNAs, introns, and intergenic spacers from complete plastomes, handle duplicated regions, detect and correct inconsistent gene names, and group homologous sequences across genomes by gene or marker name (Zhang et al., 2025a). It should then coordinate MSA of thousands of sequences for hundreds of markers using any shell-invocable alignment software the user selects. Most importantly, the tool should support configurable parallel execution of extraction tasks and marker alignments across multiple CPU cores (cf. Borowiec, 2016), aiming to process thousands of complete plastomes within hours while keeping peak memory use manageable. Finally, open source code and a modular design should allow researchers to inspect, modify, and extend its components (Wilson et al., 2014), and scriptable execution should facilitate integration into larger bioinformatic workflows (Crusoe et al., 2022).

## METHODS

### Software overview

We present PlastBurstAlign, an open-source, modular Python package that automates marker extraction and alignment for phylogenomic and comparative genomic analyses of thousands of plastid genomes. It uses associative arrays and multithreading to “burst” complete plastomes in GenBank flatfiles into constituent regions, align corresponding regions across genomes, and optionally concatenate the alignments (Figure 3). It is designed for the quadripartite plastomes typical of land plants (Twyford and Ness, 2016) and also handles non-quadripartite plastomes. Each run uses one of four extraction modes: protein-coding sequences (*cds*), introns (*int*), transfer and ribosomal RNAs (*rna*), or intergenic spacers (*igs*). In each mode, PlastBurstAlign extracts regions from all input genomes, checks for annotation discrepancies, standardizes gene and feature names, handles duplicates, sorts and filters sequences, groups them by name into separate FASTA files, and coordinates MSA. Most annotation-based extraction approaches use gene and feature names as the primary criterion for grouping putatively homologous regions (Xiang et al., 2023; Wu et al., 2025), a principle also followed here. Built-in configurations support the popular alignment software MAFFT, MUSCLE (Edgar, 2022), and Clustal Omega (Sievers et al., 2011), but users can specify any shell-invocable alignment software through a YAML configuration file. Individual marker alignments are output in FASTA and NEXUS. For optional alignment concatenation, users can choose either format and whether PlastBurstAlign sorts regions alphabetically or by feature order of the first genome processed. PlastBurstAlign logs settings, progress, warnings, and failures throughout each run, with additional diagnostics in verbose mode. PlastBurstAlign runs exclusively from the command line and has been tested in Linux, macOS, and Windows shells. The PlastBurstAlign GitHub Wiki documents installation, input and output requirements, and command-line parameters at https://github.com/michaelgruenstaeudl/PlastBurstAlign/wiki.

**Figure 3.**
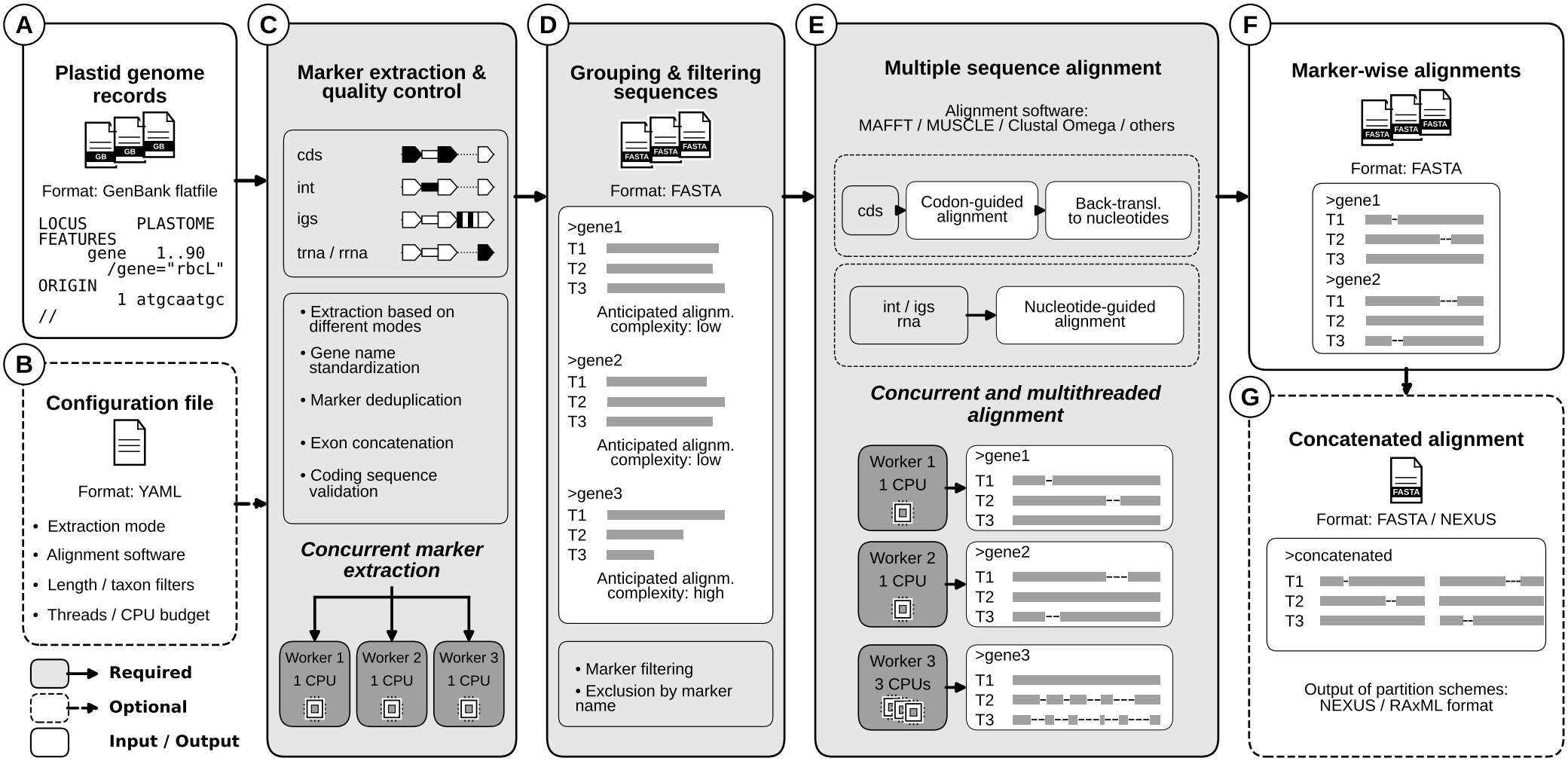
Overview of the PlastBurstAlign workflow. PlastBurstAlign accepts plastid genome records in GenBank format (A) and an optional YAML configuration file (B). It extracts markers and conducts quality control (C), then groups sequences by marker name and filters them (D). Multiple sequence alignment is distributed across CPU workers, using amino acid-guided alignment with back-translation for coding sequences and direct nucleotide alignment for other markers (E). The workflow produces marker-wise FASTA alignments (F) and can optionally concatenate them into one alignment in FASTA or NEXUS format (G).

### Gene name standardization

In annotation-based phylogenomic workflows, inconsistent gene names can cause homologous sequences to be treated as distinct loci, introducing errors or missing data (Xiang et al., 2023). To group presumably homologous regions consistently across input plastomes, PlastBurstAlign standardizes tRNA and rRNA gene names and deduplicates regions by name (Figure 3C). Several of these operations are shared with similar software (Zhang et al., 2020; Wu et al., 2025; Zhang et al., 2025a). First, PlastBurstAlign automatically standardizes tRNA gene names that vary in letter case, amino acid abbreviations, anticodons, and dash versus underscore separators. Such variation is common among plastid tRNAs (Qu et al., 2023; Zhang et al., 2025a); variation includes the presence or absence of an amino acid abbreviation alongside the anticodon (e.g., *trnA-Ala-UGC* versus *trnA-UGC*), differences in anticodon capitalization (e.g., *trnA-ugc* versus *trnA-UGC*), and alternative separators (e.g., *trnA-UGC* versus *trnA_UGC*). Such inconsistencies can inflate counts of unique genes, introns, and intergenic spacers (Wu et al., 2025). PlastBurstAlign standardizes these names in three steps: (i) for names matching the expected gene prefix, it lowercases the first three letters and uppercases the remaining prefix; (ii) it scans suffix tokens from right to left for a nucleotide triplet or three-letter amino acid abbreviation, using codon-amino acid assignments from NCBI translation table 11 (Elzanowski and Ostell, 2026); and (iii) it uppercases recognized codon tokens, converts thymine (T) to uracil (U) to unify DNA and RNA anticodon notation, and appends the anticodon with an underscore because alignment software may interpret dashes as gaps. The resulting canonical format is *trnA_UGC* (gene abbreviation plus anticodon). For example, *trnH-gug* and *trnH-GUG* both become *trnH_GUG*, while *trnA-Ala-UGC* becomes *trnA_UGC*. These standardized tRNA names explicitly identify the tRNA and its anticodon, follow plastome gene naming conventions (OGDRAW, 2026), and serve as feature keys in PlastBurstAlign for grouping annotations. When the anticodon is uncertain, PlastBurstAlign leaves it unspecified to avoid misassignment. For example, a *trnA* annotation may correspond to any of four tRNAs; if the anticodon cannot be resolved, PlastBurstAlign retains the original annotation, which the minimum taxon representation filter is likely to exclude. Second, PlastBurstAlign standardizes rRNA annotations by case-folding each label, removing punctuation and spacing except periods, and matching the result against known gene-name and RNA-product aliases (Zhang et al., 2025a). Recognized 16S, 23S, 4.5S, and 5S labels are mapped to *rrn16*, *rrn23*, *rrn4.5*, and *rrn5*, respectively. These canonical names unify capitalization and common label variants. Unrecognized labels undergo only general name standardization to avoid incorrect assignments and, like ambiguous tRNA names, are typically excluded by the minimum taxon representation filter.

### Marker deduplication

PlastBurstAlign automatically deduplicates plastome regions, including those duplicated in IRs (Wu et al., 2025), by retaining at most one instance of each standardized annotation name per genome and grouping the retained sequences across genomes. For intergenic spacers, which are named after their two flanking genes, it also checks reverse gene order and skips a spacer if its reverse-named counterpart has already been retained, preventing double-counting of the same spacer in opposite orientations.

### Exon concatenation

Amino acid-guided nucleotide alignment is preferred for protein-coding genes because it preserves reading frame and codon structure (Ranwez et al., 2018; Zhang et al., 2020). For intron-containing genes, this requires prior intron removal and exon concatenation (Alvarez-Carretero et al., 2023); otherwise, exon sequences from one genome may be erroneously aligned with intron sequences from another (see Figure 2B). The plastid genomes of most seed plants contain 18 distinct intron-containing genes (12 protein-coding and six tRNA genes), of which only *rps12* undergoes both cis- and trans-splicing (Jansen and Ruhlman, 2012). During marker extraction (Figure 3C), PlastBurstAlign reconstructs cis-spliced coding sequences by concatenating adjacent exons *in situ* (Figure 2C). For the trans-spliced gene *rps12*, it groups exons by genomic location, merges adjacent or overlapping exons, then repositions and concatenates all groups with the same gene name at the first occurrence of that name. PlastBurstAlign thus follows an approach similar to that of PlastidHub (Zhang et al., 2025a), with both tools joining exons to reconstruct complete coding sequences, including trans-spliced *rps12*.

### Coding sequence validation

Annotation errors in gene names, positions, or both occur frequently in plastid genomes (Tonti-Filippini et al., 2017; Qu et al., 2023) and can complicate sequence alignment and downstream analyses (Cai et al., 2022; Roestel et al., 2024). PlastBurstAlign therefore automatically detects and excludes potentially erroneous gene or feature annotations before MSA (Figure 3C). Specifically, PlastBurstAlign checks extracted coding sequences for completeness and valid start and stop codons, accepting alternative starts such as GTG and TTG (Hirose et al., 1999). For sequences with a valid start codon and a length not divisible by three, PlastBurstAlign trims one or two trailing nucleotides. If trimming does not yield a terminal stop codon, it logs a potential reading-frame error and excludes the sequence. Sequences with valid start and stop codons are translated *in silico* using NCBI translation table 11. Sequences with internal stop codons are also logged and excluded.

### Marker filtering by taxon representation and length

PlastBurstAlign filters the extracted plastome regions by taxon representation and sequence length (Figure 3D) to limit unnecessary computation during MSA and downstream analyses. Specifically, PlastBurstAlign applies a minimum taxon-representation filter to remove sparsely represented marker groups that may have resulted from annotation errors. For example, misspellings that the built-in name correction has missed can split homologous regions into differently named groups with highly uneven taxon representation. Without filtering, these groups can add largely empty partitions to an alignment, potentially exceeding input or memory limits of downstream software. PlastBurstAlign excludes regions represented in fewer input genomes than the user-defined threshold, specified as an absolute taxon count or a proportion greater than zero and at most one. OGU applies a similar minimum sequence-count criterion (Wu et al., 2025), but only during results visualization, which is too late to reduce the alignment workload. PlastBurstAlign also applies a minimum-length filter to exclude unusually short genome regions, such as intergenic spacers only a few nucleotides long. For example, the spacer between *ndhA* and *ndhH* comprises a single invariable nucleotide in a dataset of early-diverging flowering plants (Roestel et al., 2024); extracting and aligning it would add computational cost without contributing phylogenetic information. PlastBurstAlign skips individual regions below the user-defined threshold (in base pairs) during extraction, then removes any marker group whose longest extracted sequence remains below it before MSA. None of the other tools discussed has an equivalent length filter.

### Exclusion by marker name

PlastBurstAlign lets users exclude error-prone markers by name before MSA (Figure 3D) to avoid the more difficult removal from concatenated alignments. PlastidHub offers an equivalent feature (Zhang et al., 2025a). Markers associated with the *trnK* intron, for example, can be difficult to extract because the intron encloses the protein-coding gene *matK* (Hausner et al., 2005). If *trnK* is not annotated as an intron-containing tRNA, the intron may be misidentified as two intergenic spacers. PhyloSuite reportedly has difficulty extracting markers from this nested arrangement (Zhang et al., 2025a, p. 555). Excluding spacers bordering *trnK* in extraction mode *igs* can prevent alignment errors. Users may also exclude *rps12* in all extraction modes as a precaution. PlastBurstAlign correctly extracts this gene despite cis- and trans-splicing, but nonetheless requires accurate exon annotations; annotation errors can cause its three exons to be mistaken for separate genes (Jansen and Ruhlman, 2012). PhyloSuite reportedly fails to link separately annotated exons (Zhang et al., 2025a, p. 555), illustrating the value of excluding markers when annotations are uncertain. As a precaution, users may also exclude coding regions with “orf” in their names in *cds* mode. The numerical labels of these open reading frames often indicate the number of encoded amino acids rather than gene identity (Cui, 2006); matching numbers therefore do not establish homology, so grouping by these labels risks extracting and aligning nonhomologous regions.

### Multiple sequence alignment

PlastBurstAlign coordinates MSA across hundreds of regions extracted from input plastid genomes, grouping sequences by marker name and aligning each group independently (Figure 3E). The alignment strategy depends on the selected extraction mode. In mode *cds*, PlastBurstAlign translates validated coding sequences using translation table 11, aligns the resulting amino acid sequences, and back-translates the alignments to nucleotides (Zhang et al., 2020), thus preserving the reading frame and codon structure by inserting gaps only in multiples of three nucleotides (Ranwez et al., 2018). In modes *int*, *igs*, and *rna*, PlastBurstAlign aligns nucleotide sequences directly; mode *rna* skips translation, start and stop codon validation, and trimming to a multiple of three. Third-party command-line software performs the actual alignment. PlastBurstAlign includes built-in wrappers with tested default options for MUSCLE, Clustal Omega, and MAFFT, with MAFFT set as the default. Once installed and accessible, the wrapper invokes the selected tool without further configuration. Users can alternatively configure other alignment software via a YAML configuration file (Figure 3B): the YAML file must specify the alignment executable and input/output flags for reading FASTA input and writing a FASTA alignment to a specified output, and can include additional arguments, a custom command template, and options for protein or nucleotide input. This flexibility in alignment software choice distinguishes PlastBurstAlign from tools such as OGU and PlastidHub, which restrict MSA to MAFFT (Wu et al., 2025; Zhang et al., 2025a). This mechanism also lets PlastBurstAlign integrate alignment software yet to be developed.

### Alignment concatenation

After marker-wise alignment, users can concatenate successfully aligned markers into a single FASTA or NEXUS file (Figure 3G). PlastBurstAlign automatically writes the corresponding partition scheme in NEXUS or RAxML-NG (Kozlov et al., 2019) format to the same output path and can sort regions in the concatenated alignment alphabetically or follow feature order in the first genome processed.

### Task parallelization and memory management

As plastid phylogenomic datasets grow to thousands or even tens of thousands of genomes, plastid marker extraction and alignment software must process them within practical runtime and memory limits. For example, computing an MSA for each marker across thousands of taxa can be a major computational bottleneck (Mirarab et al., 2014) that substantially increases total runtime if computing resources are allocated without accounting for alignment complexity across different plastid markers. PlastBurstAlign addresses both runtime and memory use of large datasets through task parallelization and explicit memory management. To our knowledge, it is the only tool of its kind designed to integrate both aspects.

#### Concurrent marker extraction

PlastBurstAlign parallelizes genome parsing and marker extraction (“concurrent marker extraction”; Figure 3C) by distributing GenBank flatfiles among separate processes (“workers”) which parse records and extract markers per genome in parallel. Each worker handles one extraction task at a time, and multiple workers can run concurrently on separate CPU cores. PlastBurstAlign commits validated annotations to an indexed, disk-backed SQLite database (Gaffney et al., 2022) with write-ahead logging, reducing the need to keep the full dataset in RAM. During both marker extraction and MSA, PlastBurstAlign caps the combined number of queued and running tasks at twice the worker count to limit memory use by waiting tasks and shorten worker wait times.

#### Concurrent and multithreaded alignment

PlastBurstAlign reduces alignment runtime through two complementary forms of parallelism: concurrent marker alignment distributes independent alignments across multiple CPU cores, while multithreaded marker alignment allocates multiple threads to a single marker alignment (“concurrent and multithreaded alignment”; Figure 3E). With concurrent marker alignment alone, each alignment process uses a single thread. With multithreaded marker alignment alone, alignments run sequentially, using multiple threads per process. PlastBurstAlign implements both forms, managing concurrency across markers regardless of alignment software and assigning multiple threads to individual alignments if the alignment software supports multithreading. As in marker extraction, PlastBurstAlign distributes alignment tasks across worker processes, and each task reads only the sequences it needs from SQLite, avoiding transfer of the full dataset between processes.

The central scheduler directs parallel execution in PlastBurstAlign. It sets the launch order for marker alignments and assigns CPU cores to each, thus preventing a few complex alignments from dominating total runtime. For example, starting complex alignments early and distributing simpler alignments across the remaining cores helps prevent a few complex markers (e.g., gene *ycf1* or long intergenic spacers) from prolonging runtime. Specifically, PlastBurstAlign estimates the computational cost of each marker group from its taxon count and its sequence-length distribution; with MAFFT, the cost model also accounts for the selected alignment mode. The central scheduler then manages alignment subprocesses within a shared CPU core budget and assigns them to nonoverlapping sets of cores to avoid thread oversubscription. It launches alignments by decreasing estimated cost (i.e., the longest processing time first rule; Della Croce and Scatamacchia, 2020), allowing the most computationally demanding alignments to start early: more demanding alignments receive multiple threads at launch, while smaller, single-threaded alignments are run on the remaining cores. As shorter alignments finish, the scheduler starts queued alignments on the freed cores.

#### Reducing memory use

PlastBurstAlign uses several strategies to limit how much data it holds in memory. During plastid marker extraction, it stores extracted sequence records in a disk-backed SQLite database, decoupling Python memory requirements for sequence storage from dataset size. During sequence output, PlastBurstAlign streams records directly from the database to unaligned FASTA files and, on request, builds the concatenated NEXUS alignment in two passes. The first pass indexes taxon and partition offsets with little memory overhead, while the second streams each marker alignment directly to disk in turn. During MSA, PlastBurstAlign caps the combined number of queued and running alignment tasks and, once the cap is reached, submits one new task for each completed task; it starts an alignment subprocess only if its core allocation fits the remaining CPU budget. While peak memory use during MSA can still vary substantially, these limits reduce memory spikes caused by task accumulation and make peak aggregate resident memory easier to estimate from taxon counts and sequence lengths.

### Benchmarking

Five datasets of complete, published plastid genomes were assembled to benchmark the parallel performance of PlastBurstAlign across dataset sizes, taxonomic groups, and levels of computational complexity, with sampling ranging from taxonomically focused to broadly representative angiosperm collections. Two of the datasets are identical or nearly identical to those used to evaluate PlastidHub (Zhang et al., 2025a), providing a common basis for performance comparisons; the other three are subsets of the plastome collection analyzed by Yang et al. (2022). The smallest dataset comprises 53 angiosperm plastomes from 48 plant orders. Zhang et al. (2025a) used this dataset to compare several PlastidHub features with corresponding functionality in NOVOWrap (Wu et al., 2021), GeSeq (Tillich et al., 2017), CPGAVAS2 (Shi et al., 2019), and PhyloSuite (Zhang et al., 2020); its reuse links our benchmarks to those assessments. The largest dataset comprises 13,724 of the original 13,731 angiosperm plastomes; seven accessions (AC_000188, NC_029253, NC_029254, NC_029331, NC_029333, NC_071962, and NC_085618) were unavailable in GenBank during dataset assembly. Zhang et al. (2025a) used this collection to evaluate several features of PlastidHub and compare original annotations with reannotations generated by PGA (Qu et al., 2019); its size and taxonomic breadth allow benchmarking at the scale expected for future plastid genomic studies while preserving comparability with PlastidHub. The other three datasets are taxonomic subsets of the plastome collection analyzed by Yang et al. (2022): 155 Asteraceae plastomes from focused sampling within one family, 733 monocot plastomes spanning a major angiosperm clade, and a diverse collection of 2,585 angiosperm plastomes. Together, these datasets support benchmarking across increasing dataset sizes and varying taxonomic breadth, with plastomes previously used in comparative and phylogenomic analyses.

We benchmarked complete PlastBurstAlign runs at different thread budgets. Each budget capped the number of threads in simultaneous use. However, actual thread use can vary throughout a run. For example, marker extraction may use fewer threads than marker alignment. During extraction, worker processes run independent extraction tasks in parallel, whereas after extraction, PlastBurstAlign distributes independent marker alignments among worker processes for concurrent execution. When multithreaded marker alignment is enabled, a single alignment can use several threads from the budget. Thread budget therefore describes the parallelism configured for each run more directly than CPU count, particularly across computer systems with different hardware. Reporting thread budget alongside hardware configuration also follows general guidance for parallel performance benchmarks (Hoefler and Belli, 2015).

We benchmarked the parallel performance of PlastBurstAlign v.1.5 on two computer systems: an x86_64 workstation at Fort Hays State University (FHSU), and the Beocat high-performance computing cluster at Kansas State University. The workstation ran Python v3.14.8 on Debian GNU/Linux (kernel 6.1.0-40-amd64) and had two Intel Xeon Gold 6230R processors (2.10 GHz), 52 physical CPU cores, 104 logical CPUs, and 251.5 GiB of RAM. Beocat compute nodes ran Python v3.11.18 on Linux (kernel 5.14.0, EL9) and had two AMD EPYC 9554 processors (up to 3.76 GHz), 128 physical CPU cores, 755.1 GiB of RAM, and local NVMe scratch storage, with Slurm cgroups v2 isolating 32 physical CPU cores on one socket and 64 GiB of RAM per job. MAFFT v7.525 was used for MSA in all benchmark analyses due to its wide use in published research (Callahan et al., 2018) and because it is the only software option in comparable tools such as OGU and PlastidHub (Wu et al., 2025; Zhang et al., 2025a). We varied only the parallelization parameters and kept all other settings at their defaults.

Performance during extraction and alignment of all coding sequences (*cds*), introns (*int*), and intergenic spacers (*igs*) was benchmarked for each of the five datasets using one, two, four, eight, 16, and 32 threads. Because the term “runtime” can refer to either elapsed or CPU time, we use wall-clock time for elapsed time per run. For each configuration, wall-clock time and resident set size (RSS; the amount of memory associated with a process that resides in physical RAM) were measured; RSS is reported in GiB. Peak resident set size (“Peak RSS”) was measured for both single-process and multiprocess runs: for single-process runs, it was the highest observed RSS; for multiprocess runs, it was the highest observed sum of RSS across the benchmarked process and its child processes at a single time point. Parallel speedup was calculated as *T*_1_/*T_P_*, where *T*_1_ is the wall-clock time of the corresponding single-thread run and *T_P_* is the wall-clock time of the run with a thread budget of *P*. Speedup is reported as a fold change. Parallel efficiency was calculated by dividing the speedup by *P* and is reported as a percentage.

## RESULTS

### Benchmarking results

All 90 benchmark runs completed without marker-level failures and were included in the evaluation. Parallel performance followed the expected trends: higher thread budgets generally reduced wall-clock time and increased parallel speedup at the cost of higher peak memory use. These trends varied only modestly across dataset sizes and extraction modes.

#### Effect of parallelization on wall-clock time

Process parallelization substantially reduced wall-clock time for marker extraction and alignment, with diminishing returns at higher thread budgets. Wall-clock time generally fell through 16 threads, with inconsistent gains only from 16 to 32. The average percentage reduction was greatest from one to two threads and smallest from 16 to 32 (Figure 4). For example, doubling the thread budget from one to two reduced wall-clock time in *cds*, *int*, and *igs*, respectively, from 3.2 to 1.6 min (50.0%), 6.7 to 3.4 min (49.3%), and 21.5 to 10.8 min (49.8%) on the smallest dataset. On the largest dataset, times fell from 25.3 to 14.2 min (43.9%), 25.9 to 13.3 min (48.6%), and 3 h 45 min to 1 h 55 min (48.9%), in the same mode order. Average reductions across the three modes declined with each doubling through 16 threads. For the smallest and largest datasets, respectively, they were 46.1% and 43.3% from two to four threads, 43.8% and 32.3% from four to eight, and 40.9% and 22.8% from eight to 16. From 16 to 32 threads, changes varied by mode. In the same mode order, wall-clock time on the smallest dataset fell from 18 to 16 s (11.1%), fell from 38 to 32 s (15.8%), and rose from 1.7 to 1.8 min (5.9%). On the largest dataset, it rose from 7.4 to 8.0 min (8.1%) and fell from 3.3 to 2.9 min (12.1%) and from 20.7 to 15.8 min (23.7%). Coordination overhead likely explains the diminishing time savings and the increases at 32 threads. Wall-clock time generally decreased with increasing thread budget on both systems, and the measured times typically differed by only a few seconds (Supplemental Figure 1). The only difference in their scaling was that Beocat runs never exhibited any increases in wall-clock time, supporting the possibility that the increases seen on the FHSU workstation data were related to the overhead of coordinating additional workers and threads.

**Figure 4.**
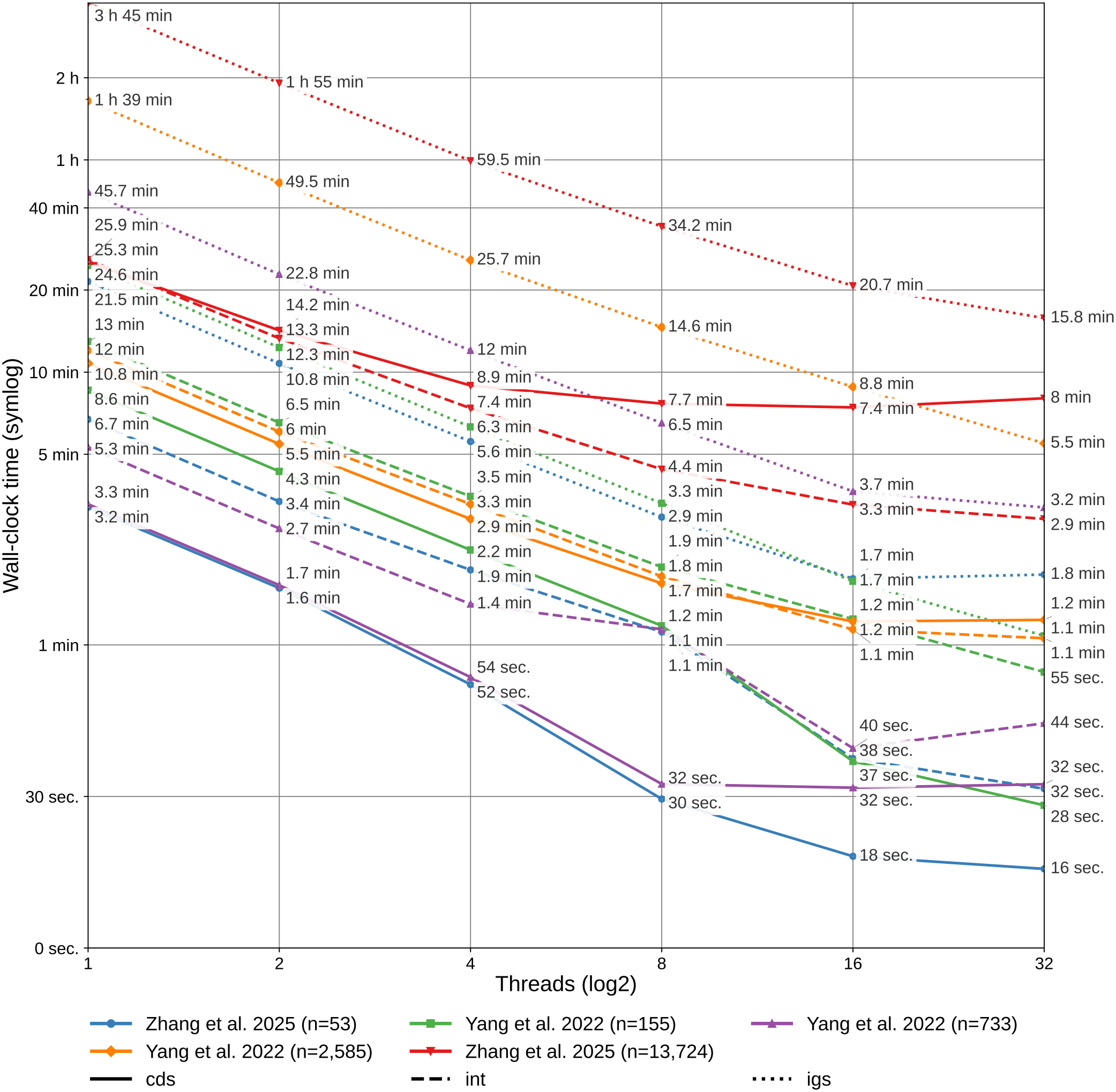
Wall-clock times of PlastBurstAlign runs under specific thread budgets. Measured times are shown at each data point for all five benchmark datasets and all three extraction modes. The thread-budget axis uses a base-2 logarithmic scale, and the wall-clock time axis uses a symmetric logarithmic scale. Benchmarks were run on the workstation at FHSU.

#### Performance differences among datasets and extraction modes

Process parallelization also increased speedup and generally raised peak memory use, with smaller speedup gains and lower efficiency at higher thread budgets. To examine these trade-offs, we plotted wall-clock time, speedup, efficiency, and peak RSS against thread budget and grouped the results by dataset size (Figure 5). We found that wall-clock time generally increased with dataset size and was longer for noncoding than for coding markers (Figure 5A), consistent with the greater complexity of aligning noncoding plastome regions. Across modes, wall-clock time was generally shortest in *cds*, intermediate in *int*, and longest in *igs*. On the two largest datasets, mode *int* ran faster than *cds* at several higher thread budgets, possibly reflecting dataset-specific differences in alignment workload. Speedup increased nearly linearly through four threads, with smaller gains thereafter (Figure 5B). The largest departures from linear scaling occurred in mode *cds* on the three largest datasets, where additional threads yielded little or no further speedup. By contrast, mode *igs* achieved the greatest speedup in 23 of 25 multithreaded comparisons, with speedups of 22.8-, 14.3-, and 18-fold at 32 threads on the three datasets of Yang et al. (2022, n=155, 733, and 2,585), respectively. On the largest dataset, the speedups at 32 threads were less pronounced: 14.3-fold in *igs*, 8.9-fold in *int*, and 3.2-fold in *cds*. Efficiency changed little from one to two threads, then declined nearly linearly with each subsequent doubling (Figure 5C). Efficiency is expected to fall when speedup grows less than proportionally to thread budget. At four threads, 14 of 15 combinations of dataset and extraction mode retained at least 80% efficiency. At 32 threads, efficiency was approximately 40% across all three modes on the smallest dataset. On the largest dataset, it was 44.6% in mode *igs*, 27.9% in *int*, and 9.9% in *cds*. Peak RSS generally increased with thread budget within each benchmark dataset but the magnitude of the increase varied markedly by dataset and extraction mode (Figure 5D). Across extraction modes, peak RSS on the smallest dataset ranged from 0.13 to 0.23 GiB at one thread and from 0.46 to 1.33 GiB at 32 threads. The corresponding ranges on the largest dataset were 1.33 to 3.07 GiB and 6.78 to 16.05 GiB. Notably, the dataset of Yang et al. (2022, n=155) had lower peak RSS than the smallest benchmark dataset within the same extraction mode. Thus, dataset size alone had limited predictive value for peak memory use.

**Figure 5.**
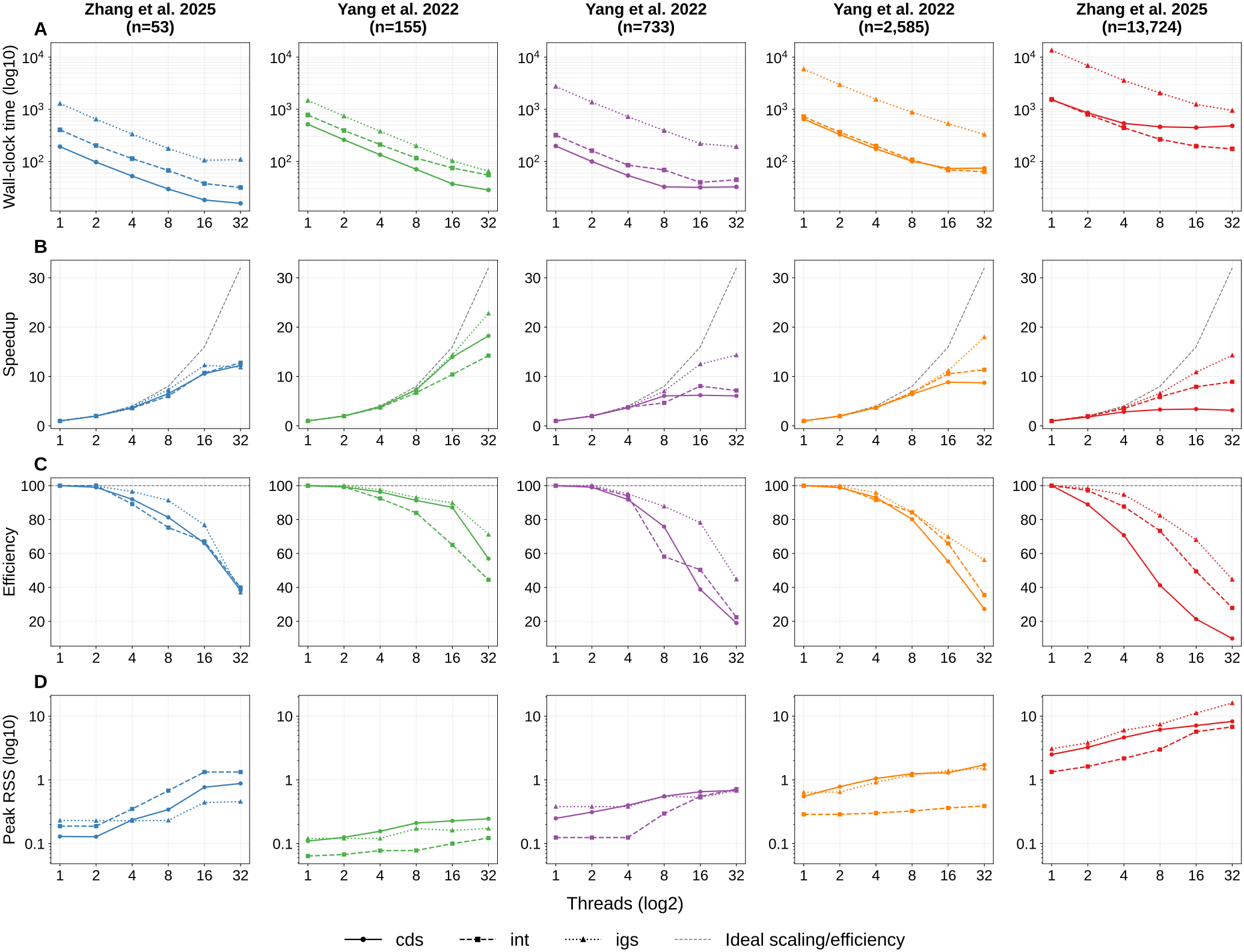
Parallel performance of PlastBurstAlign on the five benchmark datasets. Wall-clock time in seconds (A), speedup factor (B), efficiency as a percentage (C), and peak RSS in GiB (D) are plotted against thread budget for the extraction modes *cds*, *int*, and *igs*. Columns are ordered by increasing dataset size (*n*, number of plastid genomes). Reference lines indicate ideal speedup (B) and efficiency (C). The thread-budget axis uses a base-2 logarithmic scale, and the wall-clock time and peak RSS axes use base-10 logarithmic scales. Benchmarks were run on the workstation at FHSU.

## DISCUSSION

### Trade-offs between wall-clock time, speedup, and memory use

The defining feature of PlastBurstAlign is its ability to parallelize the MSA of plastome markers by running independent alignments concurrently across CPU cores and assigning multiple threads to individual alignments. Each worker hereby reads only the sequences needed for its alignment. By coordinating concurrent and multithreaded alignments, PlastBurstAlign substantially reduces wall-clock time relative to single-thread runs. However, these gains involve trade-offs among wall-clock time, CPU utilization, and memory use. For example, merely increasing the number of available CPUs may increase overhead without improving performance, while concurrent memory-intensive alignments may exhaust RAM. In the benchmarks, speedup gains diminished above four threads (Figure 5B). Under ideal linear scaling, doubling the thread budget would halve wall-clock time (Amdahl, 1967); in practice, serial work and worker coordination limit speedup, and cores can remain idle after shorter alignments finish while the longest alignments are still running. Similarly, peak memory use generally increased with the thread budget but varied with which alignments were started simultaneously and how much memory each required (Figure 5D). Beyond available CPU and memory resources, the most effective thread budget depends on highly idiosyncratic characteristics such as plastid marker count and size and how well individual alignments scale with more threads. By comparison, the practical limit on the number of input genomes depends solely on the computational resources available to the user.

### Efficiency increases due to central scheduling

The central scheduler is at the core of the PlastBurstAlign parallelization strategy. Alignment costs vary substantially with locus length and sequence divergence (Katoh and Standley, 2013), particularly for complex plastid genes such as *ycf1* and *rpoC1* and for long intergenic spacers (Roestel et al., 2024). When each alignment uses a single thread, shorter jobs can finish early, leaving most cores idle while only a few costly alignments are active. The scheduler addresses this imbalance by launching alignments in decreasing order of estimated cost (Della Croce and Scatamacchia, 2020). If the alignment software supports multithreading, costly jobs receive multiple threads while shorter jobs use the remaining cores. Moreover, all jobs share a CPU budget to avoid oversubscription. The benchmark results suggested that the central scheduler kept cores occupied as intended: efficiency changed little from one to two threads, stayed at or above 80% in 14 of 15 dataset and extraction mode combinations at four threads, and remained above 50% in most combinations at 16 threads despite steeper declines at higher budgets (Figure 5C).

### Recommendation for thread number

The benchmark results provide a basis for choosing thread budgets, and the reported wall-clock times are most useful for estimating runtimes on comparable hardware. A budget of four threads is preferable when high parallel efficiency is the priority, as all but one combination of dataset and extraction mode retained at least 80% efficiency (Figure 5C). A budget of 16 threads is a suitable choice when shorter runtimes are the priority, as it was the highest budget that reduced wall-clock time relative to the preceding one for every combination of dataset and extraction mode (Figure 4). By contrast, increasing the thread budget to 32 offered little benefit for most datasets: the increase from 16 to 32 threads yielded the smallest average reduction in wall-clock time of any tested doubling (and even lengthened some runs; Figure 5A), and speedup remained nearly unchanged in several runs (Figure 5B). Thus, for routine use, eight or 16 threads offer a practical balance between parallel efficiency and runtime across extraction modes. On a standard multicore workstation, a 16-thread budget produced complete marker alignments from 13,724 plastomes in under 21 minutes in each tested extraction mode.

### Comparison with existing tools

To evaluate the functionality and scalability of PlastBurstAlign, we compared it with three tools for plastid marker extraction and alignment: PhyloSuite, OGU, and PlastidHub. Each of these tools supports, to varying degrees, automated extraction of coding and noncoding plastome regions, gene-name standardization, IR and duplicate handling, and marker grouping. We excluded other tools whose relevant features appeared to malfunction or whose design made large-scale plastid phylogenomic analyses impractical. For example, we were unable to extract sequence features from the input plastomes with TBtools-II (Chen et al., 2023, see recordings on https://zenodo.org/records/24958369), and we discontinued its testing because the linked GitHub repository (https://github.com/CJ-Chen/TBtools-II; accessed 05 December 2026) distributes the compiled Java application without the source code needed to investigate the issue. Similarly, the Python script described by de Mestier et al. (2025) processes only one genome per run; for large datasets, users would need to orchestrate hundreds of runs and then group and align homologous markers across genomes, rendering the tool unsuitable at this scale.

We evaluated each of the three tools on the dataset of Yang et al. (2022, n=155), restricting direct comparisons to tasks with equivalent functionality because software scope and design varied. Each tool exhibited bottlenecks that would limit its scalability to datasets of thousands or tens of thousands of plastid genomes, although the affected tasks varied by tool (Supplemental Table 1). Our empirical tests of PhyloSuite revealed limitations in gene-name standardization, duplicate resolution, and alignment scalability despite documented support for multithreaded alignment with MACSE, MAFFT, and MUSCLE (Zhang et al., 2020, p. 351). For example, enabling the function ‘Resolve gene duplicates’ triggered an error, and duplicate genes, introns, and intergenic spacers inflated the marker count and required manual removal (Supplementary Table 1). Moreover, gene-name standardization was incomplete, as tRNA names differing only in anticodon capitalization remained distinct. Also, concurrent and multithreaded alignments were found to generally take considerably longer than in PlastBurstAlign, and runtimes did not scale with thread count. Our empirical tests of OGU revealed inconsistencies in marker grouping even with the rename option enabled, as well as long alignment runtimes. For example, OGU incorrectly assigned *trnS_GCT* and *trnS_GCU* (i.e., the DNA and RNA notations for the same tRNA-Ser anticodon) to separate FASTA files despite activating its rename option. OGU uses MAFFT (Katoh and Standley, 2013) as its sole built-in alignment software. Its authors reported that aligning 2,253 files took about eight hours under default single-core settings and suggested that additional CPU cores could theoretically reduce runtime (Wu et al., 2025, p. 6). We corroborated these long runtimes of OGU (Supplemental Table 1). Our empirical evaluation of PlastidHub showed that its per-job limits reduce its suitability for large-scale plastome analyses. Its GUI-driven web platform offers more features than the other two tools but caps extraction at 50 genomes per job and alignment at 150 sequences per job and 10 kb length per sequence, with server timeouts occurring even within these limits (Supplementary Table 1). Tellingly, their evaluations focused primarily on server responsiveness and throughput under simulated user loads and did not establish whether PlastidHub supports multithreaded marker extraction or alignment (Zhang et al., 2025a, Fig. 8).

## CONCLUSIONS

PlastBurstAlign is a novel software tool for automating plastid marker extraction and alignment across large sets of complete plastid genomes. It extracts coding sequences, tRNAs, rRNAs, introns, and intergenic spacers, groups sequences by marker name, standardizes feature names, handles duplicates, and supports user-selected alignment software. Its defining feature is task parallelization during both extraction and alignment, substantially reducing runtimes relative to single-thread analyses. Specifically, PlastBurstAlign combines concurrent and multithreaded processing, with a central scheduler estimating alignment costs from taxon counts and sequence-length distributions. The scheduler launches alignments in decreasing order of estimated cost, assigning multiple threads to demanding alignments and running smaller, single-threaded alignments concurrently on separate cores within a shared CPU budget to avoid oversubscription. To limit peak memory use, each worker reads only the sequences needed for its alignment from a disk-backed database, avoiding full-dataset transfers between processes. This design enables PlastBurstAlign to extract and align markers from thousands of plastomes in minutes on standard workstations. As public plastid genome records accumulate and plastid phylogenomic datasets balloon in size, PlastBurstAlign makes large-scale genomic marker alignment practical, enabling researchers to address questions about plant evolution at a scale once computationally prohibitive.

## DECLARATIONS

## Author contributions

M.G. conceived the project and coordinated software development. All authors contributed to the code; T.H. and A.W. led development of the latest versions and performed the benchmarking. M.G. wrote most of the manuscript, with contributions from T.H. and A.W. All authors read and approved the final manuscript.

## Acknowledgments

This work was supported by two NIH-funded research grants to M.G.: an R01 grant from the National Library of Medicine (R01LM014506) and a Kansas IDeA Network of Biomedical Research Excellence (Kansas INBRE) award from the National Institute of General Medical Sciences (P20 GM103418). The content of this manuscript is solely the responsibility of the authors and does not necessarily represent the official views of the National Institutes of Health. We thank Gregory Smith and Phongsavanh Mongkhonvilay for debugging early PlastBurstAlign versions and Buddha Thapa Magar for helping maintain the package on the Python Package Index; all three were affiliated with Fort Hays State University during development. We also thank the fall 2026 CIS 625 students at Kansas State University for feedback that helped refine process parallelization.

## Data availability statement

The source code of PlastBurstAlign is publicly available on GitHub at https://github.com/michaelgruenstaeudl/PlastBurstAlign. The five benchmark datasets, compiled from previously published sets of complete plastid genomes, are available on Zenodo at https://doi.org/10.5281/zenodo.17137737. Raw results and documentation from the tool comparisons are available on Zenodo at https://doi.org/10.5281/zenodo.24958369.

## Notes

https://github.com/michaelgruenstaeudl/PlastBurstAlign

https://doi.org/10.5281/zenodo.24958369

### Competing Interest Statement

The authors have declared no competing interest.

