## Supplemental Materials for "PlastBurstAlign: Parallel marker extraction and alignment across thousands of plastid genomes"

### **SUPPLEMENTARY MATERIALS** – Hamitouche et al.

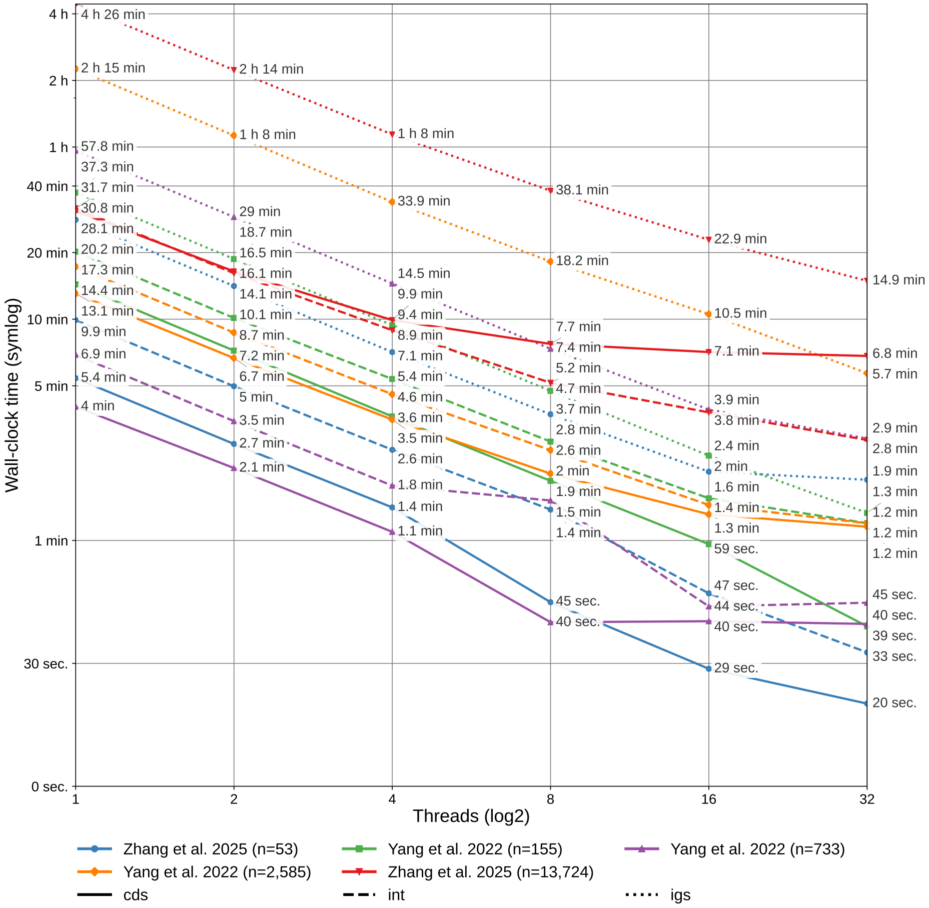



**Supplemental Figure 1:** Wall-clock times of PlastBurstAlign runs under specific thread budgets. Measured times are shown at each data point for all five benchmark datasets and all three extraction modes. The thread-budget axis uses a base-2 logarithmic scale, and the wall-clock time axis uses a symmetric logarithmic scale. Benchmarks were run on the Beocat high-performance computing cluster at Kansas State University.

**Supplemental Table 1:** Comparison of PlastBurstAlign with three tools for plastid marker extraction and alignment (PhyloSuite, OGU, and PlastidHub). Each of the tools is open-source. We assessed workflow design, support for extracting and grouping homologous markers across genomes, gene-name standardization, handling of IRs and duplicate annotations, supported alignment software, support for task parallelization, and stated input limits. Where differences in software design limited direct comparisons, we report the functionality we could assess for each tool. Raw results and documentation from this tool comparison are available on Zenodo at https://doi.org/10.5281/zenodo.24958369. Abbreviations follow the main manuscript.

| **Criterion** | **PhyloSuite** | **OGU** | **PlastidHub** | **PlastBurstAlign** |
| --- | --- | --- | --- | --- |
| Publication | Zhang et al. (2020) | Wu et al. (2025) | Zhang et al. (2025) | This study |
| Version tested | 2 | 2.0.1 | 1.0 | 1.5 |
| Source code repository | https://github.com/dongzhang0725/PhyloSuite | https://github.com/wpwupingwp/OGU | https://github.com/quxiaojian/PlastidHub | https://github.com/michaelgruenstaeudl/PlastBurstAlign |
| Programming language (GUI framework) | Python 3 (PyQt5) | Python 3 (PySide6) | Perl, Spring Boot, Vue | Python 3 |
| Deployment | Local | Local | Web | Local |
| Interface | GUI | CLI and GUI | GUI | CLI |
| Alignment software supported | MACSE, MAFFT, MUSCLE | MAFFT | MAFFT (no customization; single fixed configuration)[1] | Any command-line alignment software and full settings |
| Amino acid-guided alignment | yes[2] | no | Translation supported, but codon-aware alignment unclear | yes |
| Gene-name standardization | Incomplete, as errors for tRNAs encountered [3] | Incomplete, as errors for tRNAs encountered [4] | yes | yes |
| IR and duplicate handling | Function '*Resolve gene duplicates*', but error encountered [5] | yes | yes | yes |
| Grouping homologous regions across genomes | yes | yes | no [6] | yes |

| **Criterion** | **PhyloSuite** | **OGU** | **PlastidHub** | **PlastBurstAlign** |
| --- | --- | --- | --- | --- |
| Maximum size of input | none specified | none specified | restricted: up to 50 genomes per run for extraction [7] and up to 150 sequences or maximum sequence length less than 10 kb per run for alignment [8] | unrestricted |
| Task parallelization of marker extraction or alignment | Concurrent and multithreaded alignment [9] but runtimes do not scale with thread number | Undocumented, but log file of alignment indicates 800% CPU utilization [10] | Undocumented, with no evidence in the source code of task parallelization | Concurrent marker extraction as well as concurrent and multithreaded alignment |
| Runtime on the dataset of Yang et al. (2022, n=155) | 4, 8, and 16 threads, respectively;<br>*cds*: 11.1, 12.7, and 11.7 min;<br>*int*: 1.5, 1.8, and 1.8 min;<br>*igs*: 46.1, 48.1, and 40.8 min | Multithreading unclear (possibly 8 threads during alignment);<br>All extration modes combined (*cds*, *int*, *igs*);<br>Extraction: 4.6 s;<br>Alignment: 26.1 min | Unavailable because dataset (155 genomes) exceeds the per-run extraction and alignment limits of tool | 4, 8, and 16 threads, respectively;<br>*cds*: 2.2 min, 1.2 min, and 37 s;<br>*int*: 3.5, 1.8, and 1.2 min;<br>*igs*: 6.3, 3.3, and 1.7 min |

1 PlastidHub hardcodes a single MAFFT configuration: *--localpair --maxiterate 16* (https://github.com/quxiaojian/PlastidHub/blob/main/scripts/7.1.sequence_alignment_v1.pl, code lines 73-77).

2 See recording *PhyloSuite_03_Alignment__CDS_with_without_duplicates.mp4* at 5:09.

3 See recording *PhyloSuite_05_Alignment__INT_IGS_with_without_duplicates.mp4* at 58:12 for examples of tRNA names differing only in anticodon capitalization remaining distinct.

4 See screenshot *OGU_03_Extraction__Examples_of_incomplete_name_standardization.png* for examples of incomplete gene name standardization.

5 RuntimeError listed in *log.txt* of folder *resolve_duplicates/*; the file *duplicates_resolving_details.csv* was empty. See recording *PhyloSuite_01_Extraction.mp4* at 3:11.

6 PlastidHub writes per-genome FASTA files rather than per-marker FASTA during extraction; see recording *PlastidHub_01_Extraction.mp4* at 3:16 for evidence.

7 See recording *PlastidHub_01_Extraction.mp4* at 0:22 for evidence of 50-genome limit per extraction job; see same recording at 1:12 for timeout error.

8 See recording *PlastidHub_03_Alignment.mp4* at 0:21 for evidence of 150-genome limit per alignment job. The standalone alignment script of PlastidHub caps FASTA input at 50 sequences per file and applies a 10 kb sequence length limit (https://github.com/quxiaojian/PlastidHub/blob/main/scripts/7.1.sequence_alignment_v1.pl, code lines 69-85).

9 See recording *PhyloSuite_03_Alignment__CDS_with_without_duplicates.mp4* at 5:15.

10 See log file *OGU_03_Alignment.log*. MAFFT has built-in multithreading capability.
